# Comparing the effects of temporal regularity on brain activity during perceptual and motor timing

**DOI:** 10.64898/2026.11.30.770335

**Authors:** Mitsuki Niida, Yuxiang Yang, Toyoki Yamagata, Kenji Ogawa

## Abstract

Temporal regularity is an important factor in temporal processing, but it remains unclear whether its neural effects differ between perceptual and motor timing. We used fMRI to directly compare the effects of temporal regularity on brain activity with closely matched perceptual and motor timing tasks. Each task involved a regular or irregular auditory sequence followed by a single response. In the perceptual task, participants judged the duration of a target interval relative to a preceding interval, whereas in the motor task, they reproduced the duration of a target interval with a single timed button press. Brain activity was modeled at the time of the button press, providing a common response-centered analysis across tasks. Whole-brain and region-of-interest analyses revealed no significant difference between the tasks in the effect of temporal regularity. In contrast, when activity was averaged across the two tasks, the regular condition was associated with significantly greater left basal ganglia activity than the irregular condition. No significant regularity effect was detected within either task, and no region showed greater activity for the irregular than for the regular condition. The perceptual task also elicited greater activity than the motor task in several regions. These findings provide no evidence that the effect of temporal regularity differed between perceptual and motor timing under these task conditions. They also suggest that comparisons of perceptual and motor timing depend on how closely task structures are matched and on which task period (e.g., stimulus encoding or response) the analysis captures.

## 1. Introduction

Timing is crucial for human perception and action. Humans perceive temporal intervals in sensory events and produce timed actions in a variety of contexts. In rhythmic contexts such as music, both perceptual and motor timing operate in relation to temporal regularity. Previous studies have shown that the neural mechanisms involved in timing differ depending on whether temporal information is regular or irregular (Grahn, 2009; Grube et al., 2010a; Teki et al., 2011). This distinction has been characterized in terms of beat-based and duration-based timing (Teki et al., 2011). Beat-based timing relies on relative timing using an internal beat derived from the regularity or periodicity of an external sequence and typically occurs during the processing of rhythmic sequences such as those found in music. In contrast, duration-based timing relies on the absolute duration of individual intervals and typically occurs during the processing of single intervals or irregular sequences.

Beat processing has been associated with activity in the basal ganglia, particularly the putamen. Neuroimaging studies have shown greater basal ganglia activity during beat sequences than during nonbeat sequences (Geiser et al., 2012; Grahn and Brett, 2007; Grahn and Rowe, 2009; Kasdan et al., 2022), and impaired beat-based rhythm discrimination has been reported in patients with Parkinson’s disease (Grahn and Brett, 2009). In contrast, timing based on individual intervals has been associated with the cerebellum. Cerebellar degeneration and cerebellar stimulation have each been shown to selectively impair timing based on individual intervals while sparing beat-based timing, indicating a critical role of the cerebellum in duration-based timing (Breska and Ivry, 2021, 2020; Grube et al., 2010a, 2010b). Teki et al. (2011) directly examined this distinction with fMRI and found that beat-based timing in regular sequences preferentially recruited a striato-thalamo-cortical network involving the basal ganglia, whereas duration-based timing in irregular sequences preferentially recruited an olivocerebellar network. Further evidence for the critical roles of the basal ganglia and cerebellum in beat-based and duration-based timing, respectively, comes from a patient study showing a double dissociation in temporal prediction: patients with Parkinson’s disease were selectively impaired in rhythm-based prediction, whereas patients with cerebellar degeneration were selectively impaired in single-interval-based prediction (Breska and Ivry, 2018).

The neural distinction between beat-based and duration-based timing has been studied primarily in perceptual timing. Relatively few studies have examined this distinction in motor timing. De Pretto and James (2015) compared brain activity during beat-based and duration-based sensorimotor synchronization. Independent component analysis (ICA) identified two networks shared across conditions that were more strongly engaged during irregular synchronization; both included cerebellar regions, and one also included the basal ganglia. More recently, Emerick et al. (2025) examined reproduction of beat and nonbeat rhythms while applying transcranial direct current stimulation (tDCS) over the supplementary motor area (SMA), premotor cortex, or cerebellum, but found no effect of stimulation on reproduction accuracy. Together, these studies have not established a clear neural dissociation in motor timing comparable to that reported for beat-based and duration-based timing in perceptual timing studies such as Teki et al. (2011). However, previous perceptual and motor timing studies have differed not only in their perceptual versus motor demands but also in other aspects of their task paradigms. In particular, Teki et al. (2011) focused on a single temporal judgment, whereas the two previous motor studies required timing across a sequence of successive movements (De Pretto and James, 2015; Emerick et al., 2025). This difference makes it difficult to attribute the apparent discrepancy in the regularity effect specifically to the perceptual versus motor distinction. More generally, perceptual and motor timing recruit partially overlapping yet distinct neural systems, with both the basal ganglia and cerebellum implicated in both domains (Coull et al., 2011; Wiener et al., 2010). Thus, it remains unclear whether temporal regularity affects neural activity differently in perceptual and motor timing.

To address this question, the present study used fMRI to directly compare the effects of temporal regularity on brain activity during perceptual and motor timing. We employed regular and irregular auditory sequences in perceptual and motor timing tasks. To facilitate a direct comparison between perceptual and motor timing, we closely matched the trial timelines of the two tasks. In both tasks, participants listened to a regular or irregular sequence and made a single button-press response, either judging the final interval relative to the preceding interval or reproducing the duration of the final interval. In the regular condition of the motor task, participants timed this action based on the beat established by the preceding sequence, so that timing remained beat-based. We examined the main effects of task and regularity and the task × regularity interaction, with particular focus on whether the regularity effect differed between the two tasks.

## 2. Materials and Methods

### 2.1 Participants

Twenty-nine healthy volunteers (16 males and 13 females; mean age, 23.31 years; range, 20–31 years) participated in the experiment. Sex was self-reported. None of the participants reported any hearing impairment. No formal a priori power analysis was conducted. The target sample size was set at approximately 30 participants before data collection. Fourteen participants had experience with music or dance lessons outside of school (mean duration, 8.21 years). Twenty-eight participants were right-handed, and one participant was ambidextrous, as assessed using the Edinburgh Handedness Inventory (Oldfield, 1971) modified for Japanese participants (Hatta and Nakatsuka, 1975). Written informed consent was obtained from each participant. The experimental protocol received approval from the ethics committee of the Center for Experimental Research in Social Sciences at Hokkaido University (Approval No. R3-18; approved on March 10, 2022), and the experiments were conducted in accordance with the Declaration of Helsinki.

### 2.2 Task and stimuli

Participants performed two types of tasks in an MRI scanner: a motor timing task and a perceptual timing task. The stimuli used in both tasks were auditory sequences composed of 10 or 11 clicks (Figure 1). The clicks were sine waves (900 Hz or 1000 Hz) of 20 ms duration that faded in over the first 5 ms and faded out over the last 5 ms. In the motor timing task, participants were asked to press a button on a response pad to make two consecutive intervals equal in duration: the duration of the last interval of the sequence (i.e., the reference interval, consisting of the penultimate and last clicks) and the duration between the last click of the sequence and their button press. In the perceptual timing task, in contrast, participants were asked to judge whether the duration of a comparison interval was longer or shorter than the duration of a standard interval and to respond by pressing the button. The comparison interval was the last interval of the sequence, consisting of the penultimate and last clicks, and the standard interval was the penultimate interval, consisting of the antepenultimate and penultimate clicks.

**Figure 1:**
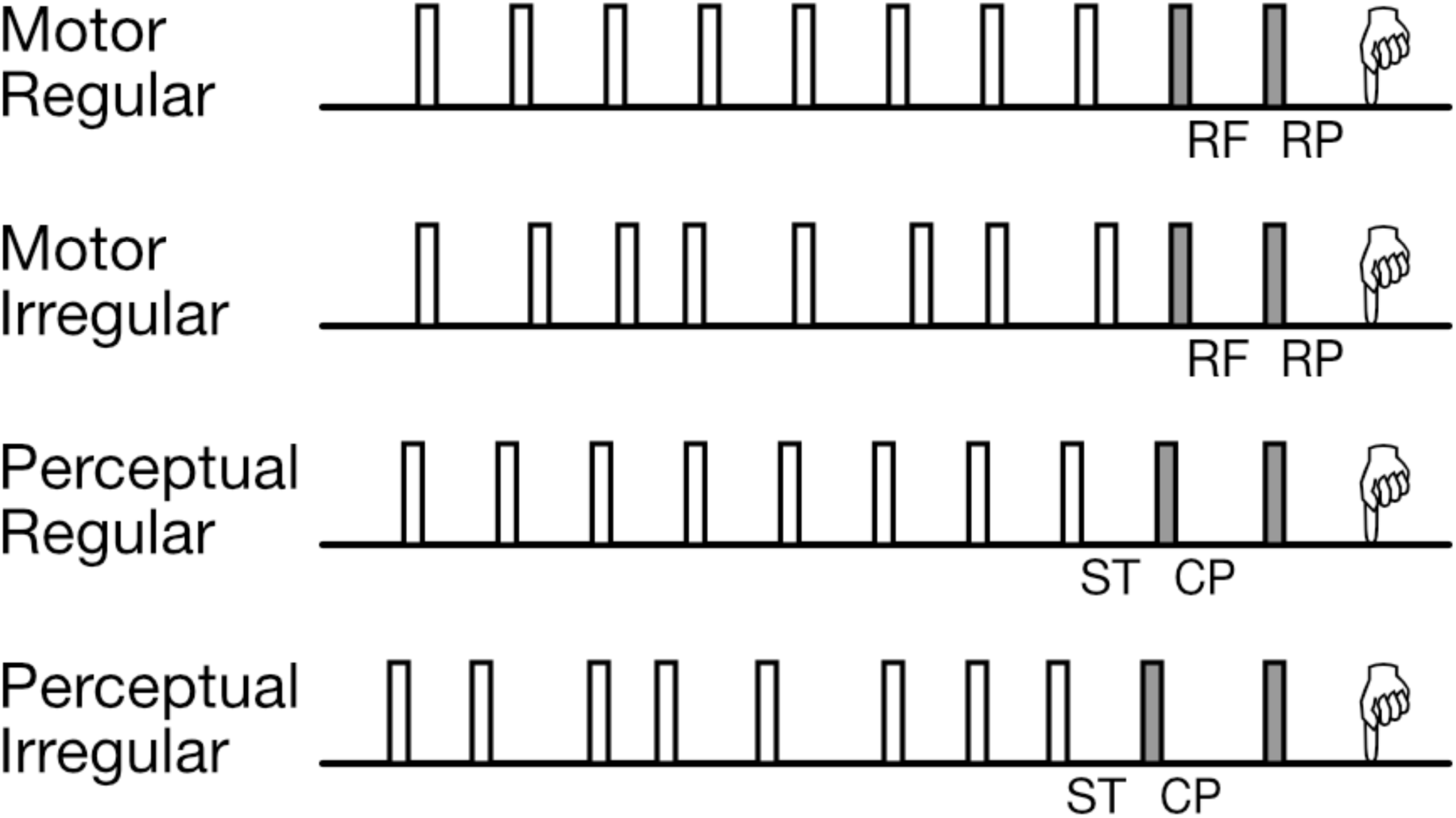
Schematics of the auditory sequences used in the experiment. Each row represents an auditory sequence in one of the four task × regularity conditions. All sequences are illustrated for the 10-click condition, and both perceptual conditions are illustrated for the long condition. Each rectangle represents a click, and the white and gray rectangles indicate clicks of different frequencies. RF, reference interval; RP, reproduction time; ST, standard interval; CP, comparison interval. The durations of RF and ST corresponded to the IOI condition. The duration from the first click to the penultimate click was identical across sequences with the same combination of IOI and click-number conditions, including across the two tasks.

In the motor timing task, there were four stimulus conditions: regularity (2), inter-onset interval (IOI; 2), click number (2), and frequency (2). In the perceptual timing task, there were five stimulus conditions, including the same four conditions as the motor timing task and length (2). Therefore, there were 16 types of stimuli for the motor timing task and 32 types of stimuli for the perceptual timing task. The regularity condition included two levels: regular and irregular. In the regular condition, the clicks were presented at a fixed IOI, making the sequence isochronous. In the irregular condition, the clicks were presented with irregular timing by applying jitter to the IOI defined in the IOI condition. The jitter was randomly applied to all intervals in each irregular sequence except the reference interval in the motor timing task and the standard and comparison intervals in the perceptual timing task. The mean absolute jitter across the intervals in each sequence was 14%, and the duration between the first and penultimate clicks was consistent across sequences with the same IOI and click number conditions. The IOI condition had two levels (500 ms and 560 ms). The click number condition had two levels (10 and 11), so the number of intervals was 9 or 10. The frequency condition included two levels: 900 Hz followed by 1000 Hz (LH) and 1000 Hz followed by 900 Hz (HL), with the frequency changing after the first eight or nine clicks.

In the motor timing task, the duration of the reference interval was consistent with the IOI condition for both regularity conditions. In the perceptual timing task, the duration of the standard interval was consistent with the IOI condition for both regularity conditions, while the duration of the comparison interval varied based on the IOI and length conditions. The comparison interval differed from the standard interval by ±15% in the regular condition and by ±20% in the irregular condition. The jitter size for the irregular sequences and the duration ratio of the comparison interval were selected based on our pilot behavioral experiment to minimize potential differences in task difficulty between the regularity conditions. The final parameter values were adjusted for the fMRI experiment by taking into account the expected increase in task difficulty due to scanner noise and with reference to a previous fMRI study (Teki et al., 2011). The length condition corresponded to the correct answer in the perceptual timing task, with the comparison interval being longer than the standard interval in the long condition and shorter in the short condition.

The total duration of the sequence differed depending on the IOI, click number, and length (only for the perceptual timing task) conditions and ranged from 4520 ms to 5620 ms in the motor timing task and from 4420 ms to 5732 ms in the perceptual timing task, with an identical mean duration of 5055 ms across the two tasks. However, the duration between the first and the penultimate clicks was the same for the sequences with the same combination of the IOI and click number conditions, even across the two tasks.

### 2.3 Task procedures

Following task instructions and practice trials, participants performed the tasks in the MRI scanner. The time course of a single 21-s block was identical for the two tasks (Figure 2). Each trial began with a white fixation cross presented at the center of the screen as a trial cue. The auditory sequence was presented, with its final click beginning 7 s after the onset of the fixation cross. The duration of the interval between the white-fixation-cross onset and the sequence onset was equal to 7 s minus the total duration of IOIs in the sequence, which ranged from 1400 ms to 2500 ms in the motor timing task and from 1288 ms to 2600 ms in the perceptual timing task, with an identical mean duration of 1965 ms in both tasks. The response period began at the onset of the last click, and participants pressed a button according to the task requirements using their index finger in both tasks. In the motor timing task, they responded by pressing the upper button on a response pad with four buttons arranged in a diamond layout. In the perceptual timing task, they responded by pressing the right button when the comparison interval was longer than the standard interval and the left button when it was shorter. One and a half seconds after the beginning of the response period, the fixation cross changed from white to black, marking the end of the response period and the beginning of a 12.5-s rest period. Participants were instructed to gaze at the fixation cross and avoid thinking about anything during the rest period. After the rest period, the procedure was repeated for the next block.

**Figure 2:**
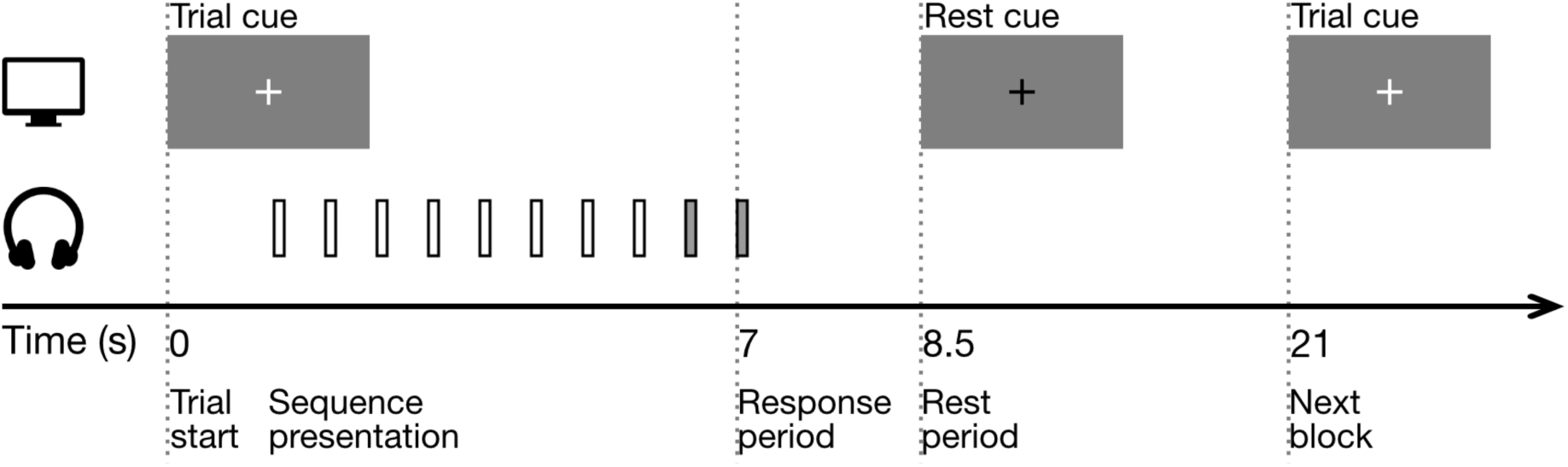
Time course of a single block. Each block began with the presentation of a white fixation cross as the trial cue. The auditory sequence was then presented and ended 7.02 s after block onset. The response period began at the onset of the last click, and participants responded according to the task requirements. The response period ended 1.5 s later, when the fixation cross changed from white to black, marking the beginning of the 12.5-s rest period.

Participants were informed only that the last two clicks of the sequence differed in frequency from the preceding clicks. For the perceptual timing task, they were also instructed that the response period was brief and to respond as quickly as possible after the last click sounded. They were also instructed not to count or move to the beat in either task.

Participants underwent two sessions, one for the perceptual timing task and one for the motor timing task. The order of the two sessions was counterbalanced across participants. Each session consisted of 32 blocks. In the perceptual timing task, one trial was allocated to each of the 32 stimulus conditions, whereas in the motor timing task, two trials were allocated to each of the 16 stimulus conditions. The 32 irregular sequences used in the experiment were generated in advance, and the same set of sequences was used for all participants. The order of the blocks was randomized in each session. Each session lasted approximately 11 min 20 s. Before the first session for each participant, the sound level of the stimuli was adjusted so that participants could comfortably and clearly hear the clicks over the background noise of the MRI scanner; this sound level was then fixed for both sessions for that participant. A T1-weighted anatomical scan was acquired after the two sessions. After the scan, participants completed a questionnaire on musical experience. The experiment was conducted in a single day and took approximately 70 min to complete, including instructions and all scans.

### 2.4 Behavioral data analysis

To compare button-press timing across conditions, we recorded reaction times in the perceptual task and reproduction times in the motor task. Both measures were defined as the duration from the onset of the response period to the onset of the button press. For each participant, we calculated the mean reaction time and mean reproduction time for each regularity condition to examine whether button-press timing differed between conditions.

For the behavioral analysis, we calculated mean task accuracy for the perceptual task and the mean and standard deviation (*SD*) of reproduction ratios for the motor task. For each trial, the reproduction ratio was calculated by dividing the reproduction time by the corresponding target IOI, thereby normalizing the reproduction time for differences in target IOI. A ratio of 1 indicates exact reproduction of the target IOI, whereas values below and above 1 indicate under-reproduction and over-reproduction, respectively. The mean and *SD* of the reproduction ratios were calculated for each participant in each regularity condition. The mean reproduction ratio was used to characterize reproduction accuracy and directional bias, whereas its *SD* was used as an index of reproduction precision, with a smaller *SD* indicating greater precision. Differences between the regular and irregular conditions were tested using paired-samples *t*-tests for each behavioral measure, with a significance level of *p* < .05. Statistical analyses of the behavioral data were performed using R (version 4.5.1; R Core Team, 2025).

### 2.5 MRI acquisition

All fMRI scans were performed on a Siemens (Erlangen, Germany) 3-Tesla Prisma scanner equipped with a 20-channel head coil at Hokkaido University. T2*-weighted echo-planar imaging (EPI) was used to acquire a total of 339 scans per session, with a gradient echo EPI sequence. The first three scans within each session were discarded to allow T1 equilibration, leaving 336 volumes for analysis. The following scanning parameters were used: repetition time (TR), 2000 ms; echo time (TE), 30 ms; flip angle (FA), 90°; field of view (FOV), 192 × 192 mm²; matrix, 94 × 94; 32 axial slices; and slice thickness, 3.50 mm with a 0.875-mm gap. T1-weighted anatomical imaging with an MP-RAGE sequence was performed using the following parameters: TR, 2300 ms; TE, 2.32 ms; FA, 8°; FOV, 240 × 240 mm; matrix, 256 × 256; 192 axial slices; and slice thickness, 0.9 mm without a gap.

### 2.6 fMRI data processing

Image preprocessing was performed using the SPM12 software (Wellcome Department of Cognitive Neurology, http://www.fil.ion.ucl.ac.uk/spm). All functional images were initially realigned to adjust for motion-related artifacts. Volume-based realignment was performed by co-registering images using rigid-body transformation to minimize the squared differences between volumes. The realigned images were then spatially normalized to the Montreal Neurological Institute (MNI) template based on the affine and non-linear registration of co-registered T1-weighted anatomical images (normalization procedure of SPM). They were resampled into 3-mm-cube voxels with B-spline interpolation. Images were spatially smoothed using a Gaussian kernel of 6 × 6 × 6 mm full width at half-maximum.

### 2.7 fMRI univariate analyses

fMRI data were analyzed using the general linear model (GLM). To provide a common response-centered model across tasks while capturing the motor timing response, only button-press events were modeled as task-related events. Because button-press timing differed across conditions, the responses were modeled as onsets rather than epochs. For each of the four combinations of task and regularity, the corresponding onsets were represented as stick functions and convolved with the canonical hemodynamic response function to form a condition-specific regressor. The six realignment parameters for each session were included as nuisance regressors. Low-frequency noise was removed using a high-pass filter with a cutoff period of 128 s. Serial correlations among successive scans were estimated using an autoregressive model implemented in SPM12.

To examine the effects of task and regularity in the 2 × 2 within-participant factorial design, we conducted a whole-brain mass-univariate analysis. For each participant, first-level contrast images were generated using a fixed-effects model for the main effects of task and regularity, the simple effects of each factor at each level of the other factor, and the task × regularity interaction. Contrast images were generated in both directions, yielding 14 contrasts in total (four main-effect contrasts, eight simple-effect contrasts, and two interaction contrasts). In accordance with our aims, the main effects, the task × regularity interaction, and the simple effects of regularity were examined, whereas the simple effects of task were reserved for follow-up characterization of a significant interaction. For each contrast examined at the second level, the participant-level contrast images were analyzed in a separate second-level random-effects analysis using a one-sample *t*-test. Activation was reported with a voxel-level threshold of *p* < .001 uncorrected for multiple comparisons and a cluster-level threshold of *p* < .05 corrected for family-wise error (FWE). For each significant cluster, up to three local maxima separated by more than 8 mm were reported, following the default settings of the SPM12 whole-brain results table.

To directly test whether the regularity effect differed between the tasks within regions previously implicated in either beat-based or duration-based timing, we also conducted a region-of-interest (ROI) analysis. We selected separate sets of ROIs for beat-based and duration-based timing. The beat-based timing ROIs comprised the bilateral caudate, putamen, and pallidum, whereas the duration-based timing ROIs comprised lobules I–II of the cerebellar vermis and lobule IX of both cerebellar hemispheres. The ROIs were anatomically defined using the original Automated Anatomical Labeling (AAL) atlas (Tzourio-Mazoyer et al., 2002). The beat-based timing ROIs were selected following Grahn and Rowe (2009). To define the duration-based timing ROIs, we identified the cerebellar peak coordinates reported for duration-based timing in Teki et al. (2011) and selected the corresponding AAL regions containing those coordinates. Mean parameter estimates (beta values) for each of the four task × regularity conditions within each ROI were obtained from the participant-level fixed-effects model. For each ROI, the parameter estimates were analyzed using a 2 × 2 repeated-measures ANOVA, with task and regularity as within-participant factors. To correct for multiple comparisons across ROIs, Bonferroni-adjusted *p* values were calculated separately within the beat-based and duration-based ROI families, which comprised six and three ROIs, respectively. Statistical analyses of the ROI beta values were performed using R (version 4.5.1; R Core Team, 2025).

To further evaluate the task × regularity interaction, we conducted a supplementary Bayesian analysis for each of the nine ROIs. For each participant and ROI, an interaction contrast was calculated from the mean beta values as D = (PR − PI) − (MR − MI) (P, perceptual task; M, motor task; R, regular condition; I, irregular condition). The interaction contrasts were analyzed using two-sided Bayesian one-sample *t*-tests with a null value of zero. We used the Jeffreys–Zellner–Siow (JZS) approach (Rouder et al., 2009), with a zero-centered Cauchy prior on the standardized effect size under the alternative hypothesis and the default scale parameter *r* = √2/2 (approximately 0.707). Bayes factors were expressed as *BF*₀₁, representing the relative evidence for the null hypothesis of no interaction over the alternative hypothesis. To assess sensitivity to the prior specification, the analyses were repeated with scale parameters of *r* = 0.5, 1, and √2. The analyses were performed using the BayesFactor package (version 0.9.12-4.8) in R.

## 3. Results

Following screening of the behavioral and preprocessed fMRI data, three participants were excluded, leaving a final sample of 26 participants for all subsequent behavioral and fMRI analyses. Two of these participants were excluded because of a response rate below 50% in at least one of the two tasks. The remaining participant was excluded because of excessive head motion; their mean framewise displacement (FD; Power et al., 2012) across the two sessions was more than 2 SDs above the sample mean.

### 3.1 Behavioral analysis

Since the button-press onsets were modeled in the fMRI analysis, we examined whether button-press timing actually differed between the regularity conditions in each task. Reaction time for the perceptual task was significantly shorter in the regular than in the irregular condition (regular: *M* = 790.63 ms, *SD* = 115.44; irregular: *M* = 820.58 ms, *SD* = 126.08; *t*(25) = 2.49, *p* = .020). Reproduction time for the motor task was significantly shorter in the regular than in the irregular condition (regular: *M* = 605.00 ms, *SD* = 47.04; irregular: *M* = 643.50 ms, *SD* = 74.08; *t*(25) = 4.43, *p* < .001).

Regarding task performance, task accuracy in the perceptual timing task did not significantly differ between the regular and irregular conditions (*t*(25) = −1.79, *p* = .085, *d* = −0.36; Figure 3a). In the motor timing task, the mean reproduction ratio was significantly lower in the regular than in the irregular condition (*t*(25) = 4.27, *p* < .001, *d* = 0.52; Figure 3b), indicating greater over-reproduction in the irregular condition. The *SD* of the reproduction ratio was also significantly lower in the regular condition than in the irregular condition (*t*(25) = 2.16, *p* = .041, *d* = 0.51; Figure 3c), indicating greater reproduction precision in the regular condition.

**Figure 3:**
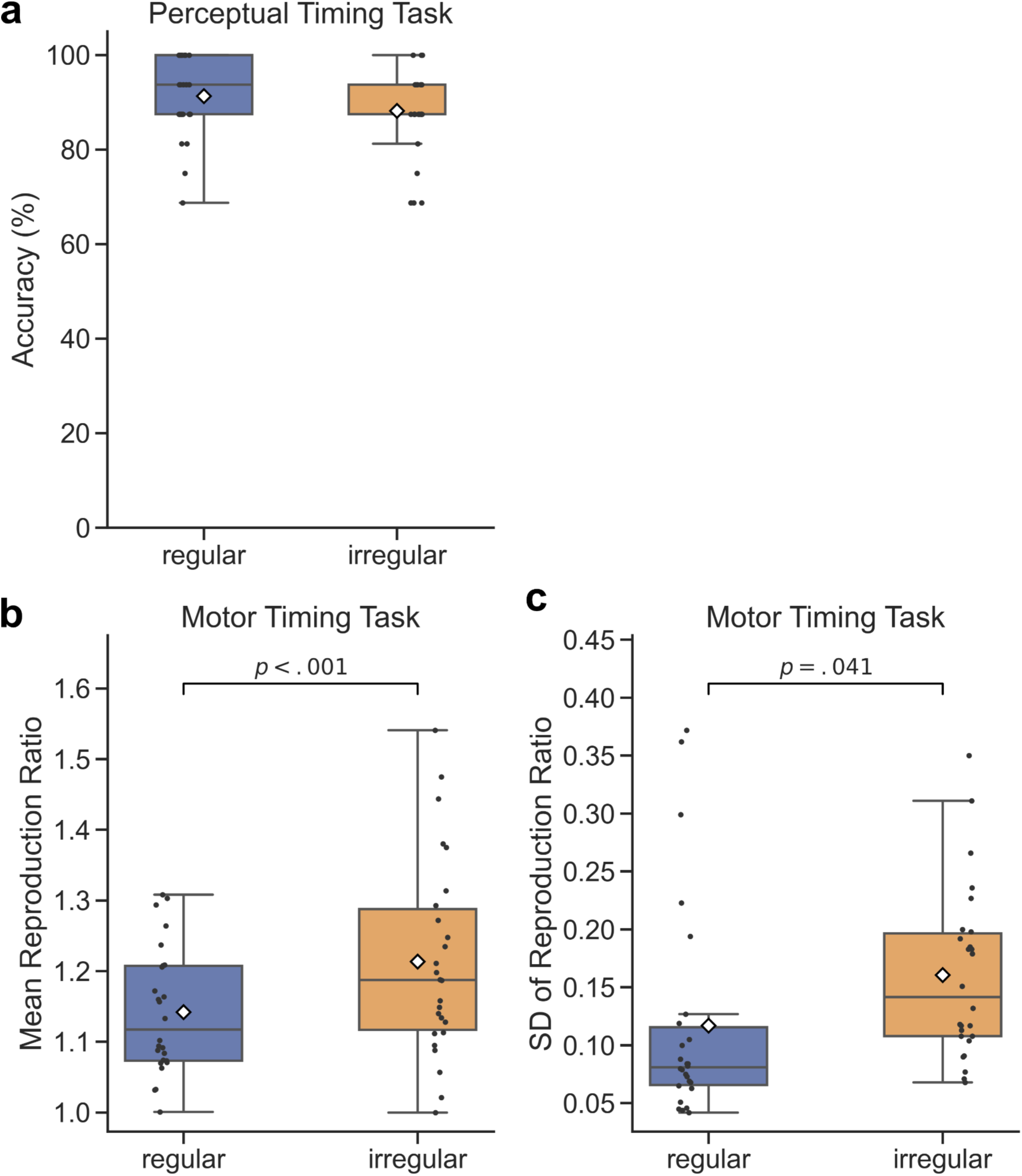
Behavioral performance in the perceptual and motor timing tasks. (a) Accuracy in the perceptual timing task. (b) Mean reproduction ratio in the motor timing task. (c) *SD* of the reproduction ratio in the motor timing task. Each dot represents the value for an individual participant. Boxplots show the median (horizontal line), mean (white diamond), interquartile range (box), and whiskers extending to the most extreme values within 1.5 times the interquartile range from the lower and upper quartiles. *P* values indicate paired-samples *t*-test comparisons between the regular and irregular conditions (*n* = 26).

### 3.2 fMRI whole-brain analysis

To compare the regularity effect between perceptual and motor timing, we first tested the task × regularity interaction in both directions: (perceptual regular − perceptual irregular) > (motor regular − motor irregular) and the reverse contrast. Neither contrast yielded significant clusters.

We then examined the main effects. For the main effect of task, the perceptual > motor contrast showed significant activation in several motor-related regions, including a large cluster encompassing the left precentral and postcentral gyri, as well as the right precentral gyrus, left SMA, and right cerebellar lobule VI. Additional activation was observed in bilateral cerebellar regions, as well as in frontal and parietal regions, the thalamus, and the insula (Figure 4, Table 1). No significant clusters were observed for the motor > perceptual contrast. For the main effect of regularity, the regular > irregular contrast showed significant activation in left basal ganglia regions, including the putamen and pallidum (Figure 5, Table 2). No significant clusters were observed for the irregular > regular contrast.

**Figure 4:**
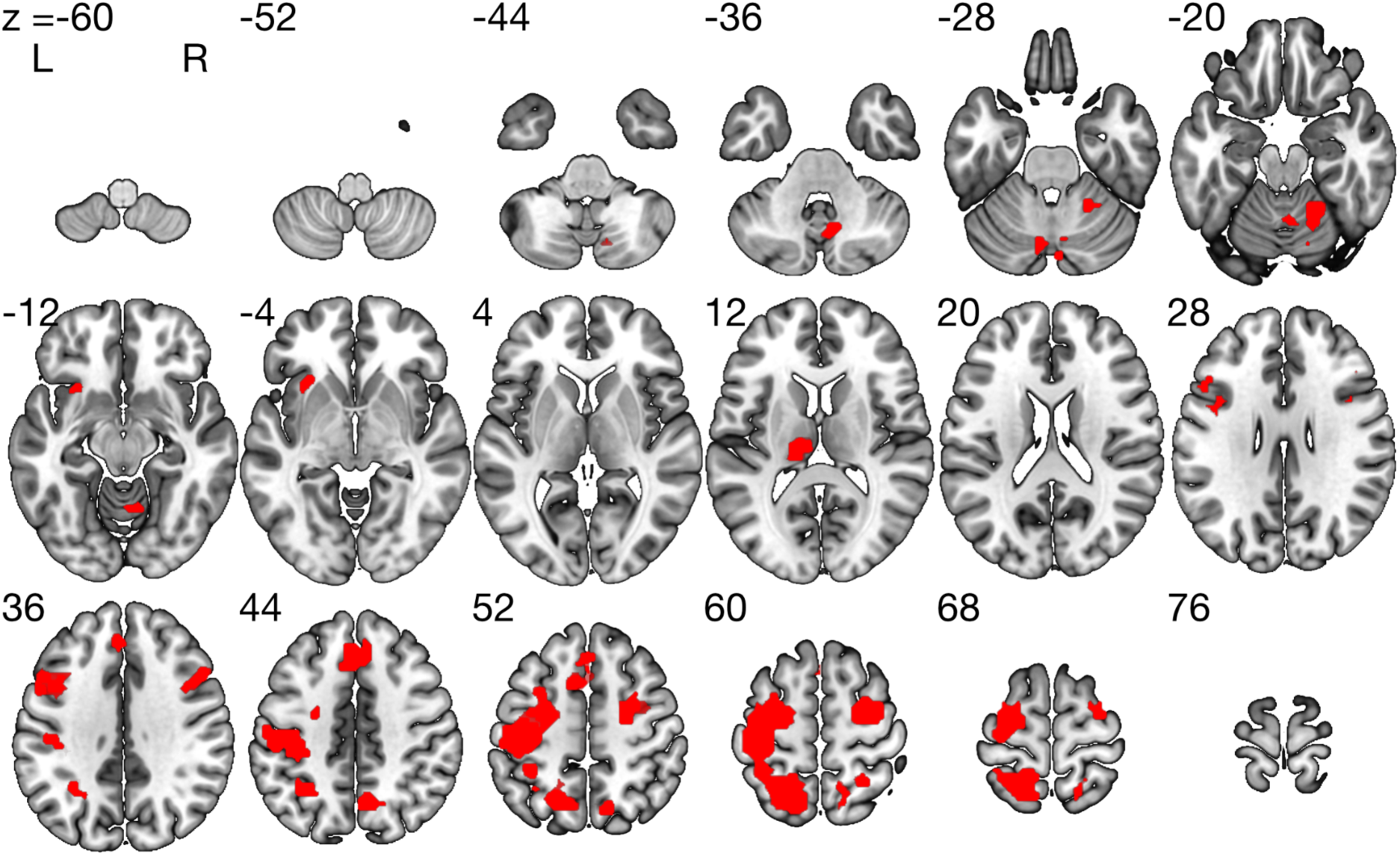
Brain regions showing greater activity in the perceptual than in the motor timing task. Whole-brain statistical map for the perceptual > motor contrast. Activation was displayed with a voxel-level threshold of *p* < .001 uncorrected for multiple comparisons and a cluster-level threshold of *p* < .05 corrected for family-wise error (FWE). See Table 1 for anatomical regions and peak voxel coordinates.

**Figure 5:**
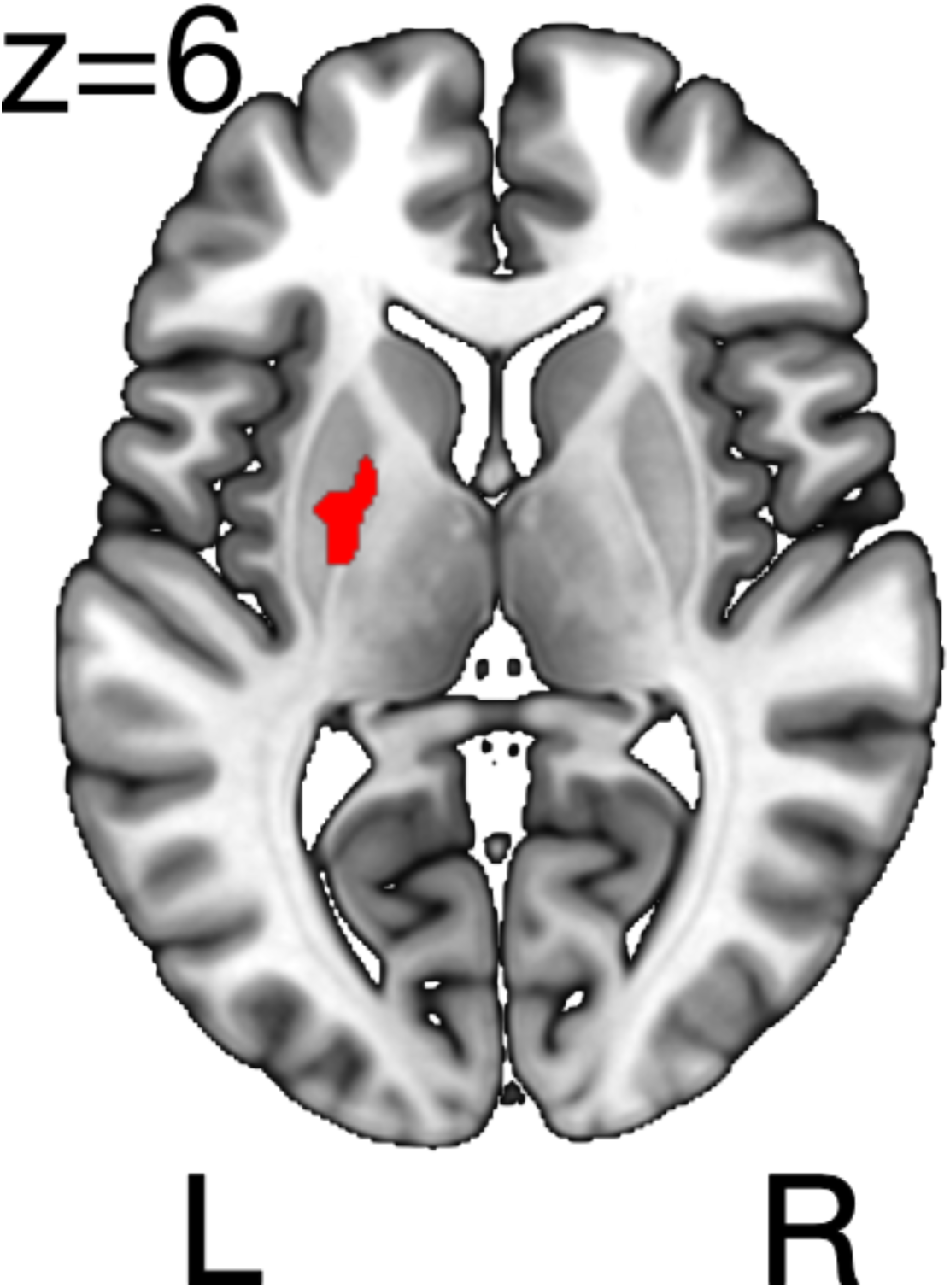
Brain regions showing greater activity in the regular than in the irregular condition. Whole-brain statistical map for the regular > irregular contrast. Significant activation was observed in the left putamen and pallidum. Activation was displayed with a voxel-level threshold of p < 0.001 uncorrected for multiple comparisons and a cluster-level threshold of p < 0.05 corrected for family-wise error (FWE). See Table 2 for peak voxel coordinates and statistical details.

**Table 1:** Brain regions showing greater activity in the perceptual than in the motor timing task.

| Anatomic region |  | Brodmann area | voxels | MNI coordinates |  |  | *t*-value |
|  |  |  |  | x | y | z |  |
|---|---|---|---|---|---|---|---|
| L | Precentral gyrus | 6 | 1268 | -33 | -13 | 65 | 7.89 |
| L | Postcentral gyrus | 3 |  | -39 | -25 | 47 | 7.46 |
| R | Cerebellar lobule VI | - | 112 | 21 | -52 | -22 | 7.59 |
| R | Dorsolateral superior frontal gyrus | 6 | 203 | 27 | -7 | 59 | 6.15 |
| R | Precentral gyrus | 6 |  | 36 | -10 | 62 | 5.70 |
| L | Inferior frontal gyrus, pars triangularis | 45 | 116 | -54 | 17 | 32 | 5.91 |
|  | Vermis lobule VIII | - | 94 | 6 | -64 | -34 | 5.80 |
| L | Cerebellar Crus II | - |  | -9 | -73 | -31 | 4.55 |
| R | Cerebellar Crus II | - |  | 6 | -79 | -31 | 4.37 |
| R | Precuneus | 7 | 138 | 12 | -67 | 50 | 5.71 |
| R | Superior parietal gyrus | 7 |  | 27 | -49 | 59 | 4.22 |
| L | Thalamus | - | 60 | -12 | -19 | 11 | 5.69 |
| L | Medial superior frontal gyrus | - | 183 | 0 | 29 | 47 | 5.39 |
| R | Medial superior frontal gyrus | 32 |  | 6 | 35 | 41 | 5.15 |
| L | Supplementary motor area | 6 |  | -9 | 11 | 53 | 5.06 |
| R | Inferior frontal gyrus, pars opercularis | 44 | 63 | 51 | 17 | 35 | 5.29 |
| R | Inferior frontal gyrus, pars triangularis | - |  | 45 | 23 | 32 | 3.72 |
| L | Insula | - | 36 | -33 | 17 | -4 | 4.49 |

Anatomical regions, peak voxel coordinates, and *t* values are reported for each significant activation. Activation was reported with a voxel-level threshold of *p* < .001 uncorrected for multiple comparisons and a cluster-level threshold of *p* < .05 corrected for family-wise error (FWE). L, left hemisphere; MNI, Montreal Neurological Institute; R, right hemisphere.

**Table 2:** Brain regions showing greater activity in the regular than in the irregular condition.

| Anatomic region |  | Brodmann area | voxels | MNI coordinates |  |  | *t*-value |
|  |  |  |  | x | y | z |  |
|---|---|---|---|---|---|---|---|
| L | Pallidum | - | 39 | -24 | -10 | 5 | 5.10 |
| L | Putamen | - |  | -21 | -1 | 11 | 4.43 |

Anatomical regions, peak voxel coordinates, and *t* values are reported for each significant activation. Activation was reported with a voxel-level threshold of *p* < .001 uncorrected for multiple comparisons and a cluster-level threshold of *p* < .05 corrected for family-wise error (FWE). L, left hemisphere; MNI, Montreal Neurological Institute; R, right hemisphere.

To examine the effects of temporal regularity within each task in the present paradigm, we also tested the simple effects of regularity within the perceptual and motor timing tasks. None of the four simple-effect contrasts (perceptual regular > perceptual irregular, perceptual irregular > perceptual regular, motor regular > motor irregular, and motor irregular > motor regular) yielded significant clusters at the predefined threshold.

### 3.3 fMRI ROI analysis

To directly examine the effects of task and regularity on activity in core regions of the beat-based and duration-based timing networks, we conducted ROI analyses using predefined beat-based and duration-based timing regions (Figures 6 and 7). None of the ROIs showed a significant task × regularity interaction. A significant main effect of task was observed in the right cerebellar lobule IX, with greater activity in the perceptual than in the motor task (*F*(1, 25) = 9.53, *p*_Bonf_ = .015, η_p_^2^ = .28). A significant main effect of regularity was observed in the left pallidum, with greater activity in the regular than in the irregular condition (*F*(1, 25) = 11.22, *p*_Bonf_ = .015, η_p_^2^ = .31). No other ROIs showed significant main effects.

**Figure 6:**
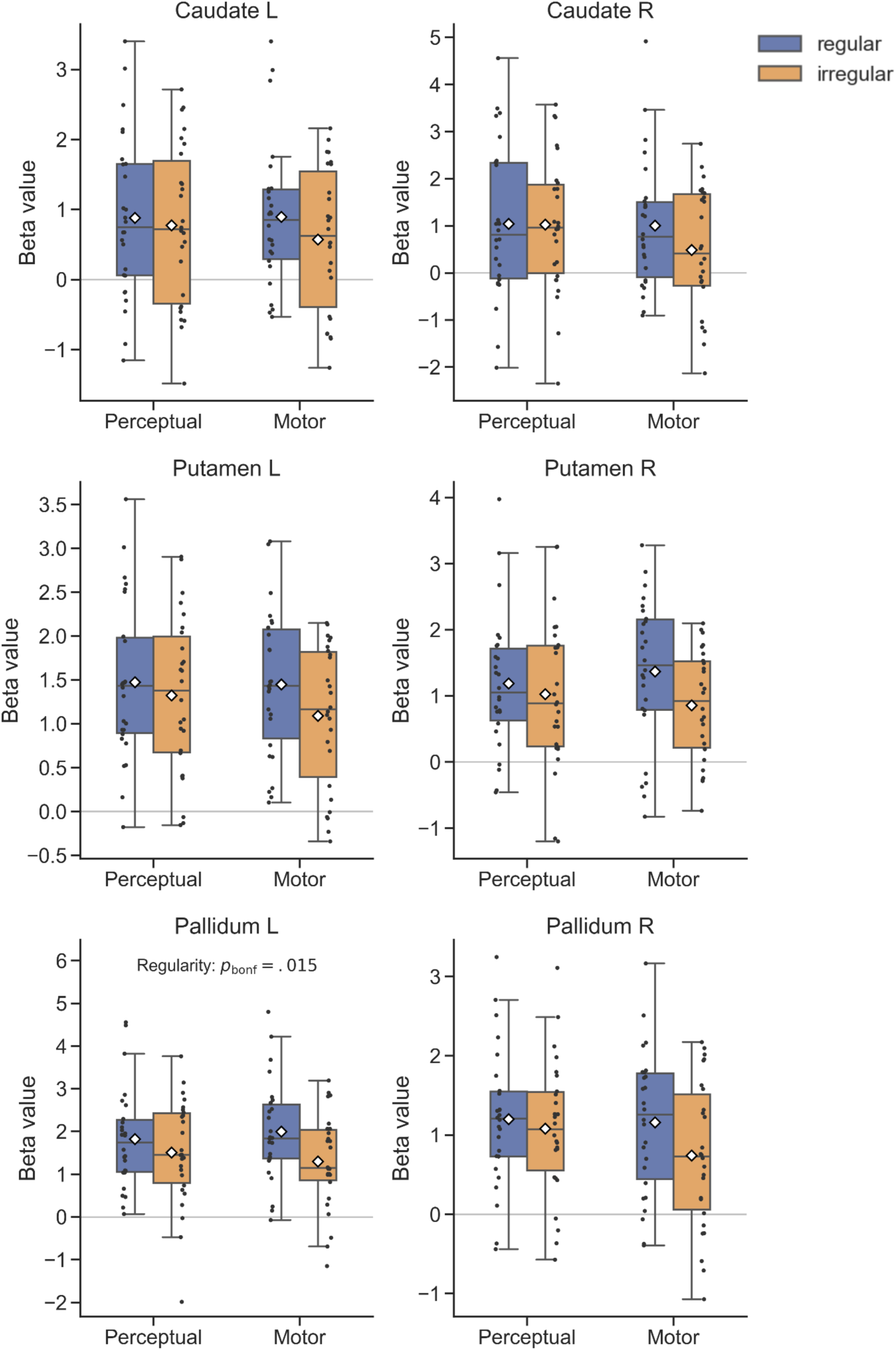
Mean parameter estimates (beta values) in the beat-based timing ROIs. Parameter estimates were extracted from the predefined bilateral caudate, putamen, and pallidum ROIs. L, left hemisphere; R, right hemisphere. Each dot represents the value for an individual participant. Boxplots show the median (horizontal line), mean (white diamond), interquartile range (box), and whiskers extending to the most extreme values within 1.5 times the interquartile range from the lower and upper quartiles. The Bonferroni-adjusted *p* value for the significant main effect of regularity is shown (*n* = 26).

**Figure 7:**
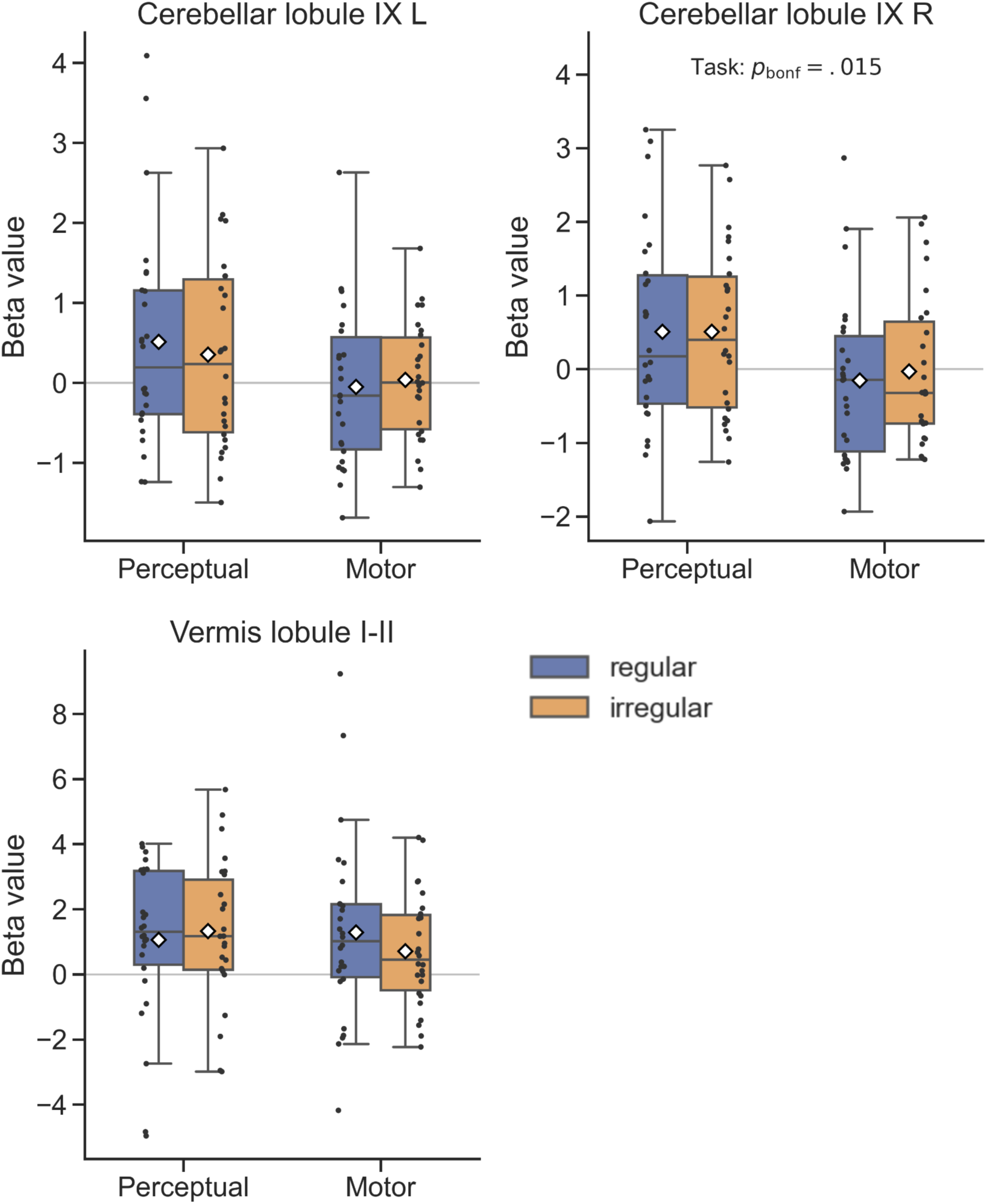
Mean parameter estimates (beta values) in the duration-based timing ROIs. Parameter estimates were extracted from the predefined cerebellar vermis I–II and bilateral cerebellar lobule IX ROIs. L, left hemisphere; R, right hemisphere. Each dot represents the value for an individual participant. Boxplots show the median (horizontal line), mean (white diamond), interquartile range (box), and whiskers extending to the most extreme values within 1.5 times the interquartile range from the lower and upper quartiles. The Bonferroni-adjusted *p* value for the significant main effect of task is shown (*n* = 26).

The Bayesian analysis of the task × regularity interaction yielded *BF*₀₁ values ranging from 2.06 to 4.41 across the nine ROIs under the default prior (*r* = √2/2). Although these Bayes factors favored the null hypothesis in all ROIs, the evidence was generally weak to moderate. The prior sensitivity analysis showed that *BF*₀₁ remained greater than 1 across all ROIs for the examined prior scales (*r* = 0.5, 1, and √2), although the strength of evidence varied depending on the prior scale (Supplementary Table S1).

## 4. Discussion

The present study aimed to examine whether the effect of temporal regularity on brain activity differed between perceptual and motor timing. To address this question, we compared regular and irregular conditions across closely matched perceptual and motor timing tasks and examined brain activity using whole-brain and ROI analyses of the fMRI data. The results showed that no significant task × regularity interaction was observed in either analysis. Bayesian ROI analyses of the interaction also favored the null hypothesis, with weak-to-moderate evidence. However, when activity was averaged across the two tasks, the regular condition elicited greater activity than the irregular condition in the left basal ganglia, whereas no significant regularity effects were detected within either task. Main effects of task were also observed, with greater activity in the perceptual than in the motor task.

Taken together, these findings provide no evidence that the regularity effect differed between perceptual and motor timing. One possible explanation is that the absence of a detectable difference in the regularity effect between the two tasks resulted from the closely matched task structures. Previous perceptual and motor timing studies have reported different patterns of regularity-related neural activity (De Pretto and James, 2015; Teki et al., 2011), but these studies also differed substantially in task structure. In Teki et al. (2011), participants made a single temporal judgment after each sequence, and the fMRI acquisition was designed to capture activity associated primarily with the end of the stimulus sequence, during which the temporal information for the perceptual judgment was processed. In contrast, De Pretto and James (2015) examined sensorimotor synchronization over extended blocks in which auditory stimulation and successive timed movements occurred together. Thus, the two studies differed not only in whether timing was perceptual or motor, but also in the temporal structure of the task and in the temporal focus of the fMRI analysis. In the present study, the two tasks were closely matched in their trial timelines, including the timing of sensory input and the response period. Their overt response requirements were also closely matched, as both tasks required a single button press during the response period. For the motor task, this meant that only a single timed action was required, in contrast to the successive timed movements required in previous motor timing studies (De Pretto and James, 2015; Emerick et al., 2025). Accordingly, the absence of a detectable difference under the more closely matched task structures used here suggests that the apparent differences in regularity-related neural activity between previous perceptual and motor timing studies may have reflected differences in task structure.

Importantly, temporal regularity significantly modulated brain activity across the two tasks. This finding indicates that the absence of a task × regularity interaction cannot simply be attributed to a lack of regularity-related neural activity. The regular condition elicited greater activity than the irregular condition in the left putamen and pallidum in the whole-brain analysis. Consistent with this finding, the ROI analysis also showed a significant regularity effect in the left pallidum. These findings are broadly consistent with previous evidence from perceptual timing studies showing that the basal ganglia, particularly the putamen, are involved in beat-based timing (Grahn and Brett, 2007; Grahn and Rowe, 2009; Teki et al., 2011). Much of this previous evidence was obtained from analyses focused on brain activity during stimulus presentation. However, Teki and Griffiths (2016) reported greater striatal activity for more regular sequences when fMRI acquisition focused on the manipulation and retrieval of temporal information from working memory, rather than on earlier stimulus presentation or the subsequent motor response. This finding suggests that the relationship between temporal regularity and basal ganglia activity is not limited to the period of stimulus presentation. The present study further supports this possibility by showing regularity-related basal ganglia activity when the analysis was centered on the response by modeling button-press onsets as task-related events. It should be noted, however, that neither study completely isolated activity during the targeted post-stimulus period or motor response from activity associated with the preceding stimulus sequence.

The detailed pattern of the regularity effect was more complex. Although the putamen was identified in the whole-brain analysis, the regularity effect was not significant in either putamen ROI. This is not fully consistent with previous evidence emphasizing the putamen as a key basal ganglia region for beat processing (Araneda et al., 2017; Grahn and Rowe, 2013, 2009; Hoddinott and Grahn, 2024; Kasdan et al., 2022). The pallidum, by contrast, showed a consistent effect across the whole-brain and ROI analyses. While the putamen has received greater attention in previous studies, pallidal involvement in beat processing has also been reported (Grahn and Brett, 2007; Grahn and Rowe, 2009). A further difference from previous findings was the absence of any region showing significantly greater activity for the irregular than for the regular condition in either analysis. In particular, no such effect was observed in the cerebellum, despite previous evidence indicating a critical role of the cerebellum in duration-based timing (Breska and Ivry, 2021, 2020; Grube et al., 2010a, 2010b). Interestingly, De Pretto and James (2015) reported a reverse directional pattern in motor timing, with greater cerebellar activity in the irregular than in the regular condition, whereas no significantly greater activity in the regular than in the irregular condition was reported. Taken together, the present results did not show the full dissociation between basal ganglia involvement in beat-based timing and cerebellar involvement in duration-based timing reported in previous studies (Breska and Ivry, 2018; Teki et al., 2011).

Although temporal regularity significantly modulated brain activity across the two tasks, neither task showed a significant regularity effect when examined separately. The nonsignificant within-task effects raise the possibility that the neural effects of regularity were relatively small within each task, which may in turn have limited the sensitivity to detect a task-dependent difference. Nevertheless, the behavioral results indicated a benefit of temporal regularity in both tasks, suggesting that the task manipulation had measurable consequences. In the perceptual task, accuracy was comparable between the regular and irregular conditions despite the smaller standard–comparison difference in the regular condition, whereas in the motor task, regularity improved both the accuracy and precision of interval reproduction. Given these behavioral effects, the nonsignificant within-task neural regularity effects are unlikely to be explained simply by an ineffective regularity manipulation. Instead, differences in the temporal focus of the fMRI analysis may have contributed to the discrepancy with previous studies (De Pretto and James, 2015; Teki et al., 2011). As discussed above, regularity-related activity is not necessarily restricted to stimulus presentation (Teki and Griffiths, 2016). However, the temporal focus of the analysis may affect which aspects of regularity-related processing are most strongly reflected in the estimated response. Overall, the nonsignificant interaction should not be interpreted as evidence that perceptual and motor timing share a common neural mechanism for processing temporal regularity.

Moreover, the perceptual task elicited greater activity than the motor task across several brain regions, including motor-related regions. This indicates that closely matching the task structure did not eliminate overall neural differences between the two tasks. Thus, the nonsignificant interaction cannot simply be attributed to the two tasks being largely indistinguishable in neural activity. Even so, the observed task difference does not necessarily reflect differences in the neural mechanisms underlying perceptual and motor timing per se. Several task differences unrelated to timing may have contributed to the observed task effect. In particular, differences in button-response requirements may have been reflected in the greater activity observed in the perceptual than in the motor task. Although the response period occurred at the same point in the trial across tasks, the perceptual task required selection between two buttons, whereas the motor task involved a single predetermined button. The lateralization of the activity in motor-related regions was also consistent with the use of the right hand for responding. Another consideration is that task difficulty was not directly matched between the two tasks. Equating difficulty across perceptual and motor timing is not straightforward because the two tasks do not provide directly comparable measures of performance.

More broadly, these issues highlight the difficulty of directly comparing perceptual and motor timing. Meta-analytic studies using perceptual–motor or sensory–sensorimotor classifications have reported both common and category-dependent neural substrates (Naghibi et al. 2024; Nani et al. 2019; Schwartze et al. 2012; Wiener et al. 2010). However, the distinction between perceptual and motor timing is often accompanied by systematic differences in other task characteristics. For example, Wiener et al. (2010) grouped structurally different tasks, including paced tapping and interval production/reproduction, within the motor timing category. Similar heterogeneity was evident in Schwartze et al. (2012), who noted that sensory timing studies were more often nonsequential, whereas sensorimotor timing studies more often involved sequential processing. More specifically, Naghibi et al. (2024) found that sequential stimuli from rhythm perception tasks made a predominant contribution to the right dorsal striatal cluster identified in the perceptual timing category, suggesting that the apparent perceptual–motor difference was influenced by the uneven distribution of sequential tasks across the two categories. Therefore, differences identified between perceptual and motor timing in meta-analyses cannot necessarily be attributed solely to the perceptual–motor timing distinction and may also reflect differences in other aspects of task design.

Directly comparing perceptual and motor timing within a single experiment can minimize the influence of differences in other aspects of task design, but this does not necessarily isolate the processes specific to perceptual and motor timing. Bueti et al. (2008) matched sensory components, memory and attentional demands, and temporal planning requirements, and controlled for motor differences, but their perceptual task still involved a timed motor response. In contrast, Bueno et al. (2024) tightly matched the analyzed encoding period across tasks using an identical reference interval, but this period preceded the subsequent perceptual discrimination or motor reproduction and therefore did not include motor timing itself. These examples highlight the difficulty of clearly isolating perceptual and motor timing processes even when task structure is closely matched. The same difficulty applies to the present study. As discussed above, differences in response selection and task difficulty remained and may have contributed to the observed task effect. The interpretation of a direct comparison therefore depends on which components of the tasks are matched and which stage of temporal processing is analyzed. A fuller characterization of the neural differences between perceptual and motor timing may require converging evidence across studies that differ in the task components they match and the processing stages they examine. These considerations are also relevant to the interpretation of the nonsignificant task × regularity interaction observed here.

Two limitations should be considered when interpreting these findings. First, statistical sensitivity to small task-dependent effects may have been limited by the final sample size of 26 participants. Although the Bayesian ROI analyses favored the null hypothesis, the evidence was only weak to moderate and therefore does not exclude the possibility of a small task-dependent difference in the regularity effect. Larger samples would allow more precise estimation of such task-dependent effects.

A second limitation is that the present analysis was not designed to isolate different stages of regularity processing. Although both tasks required timing a target interval relative to a preceding reference interval, the critical timing process occurred at different points within the trial: during the final interval in the perceptual task and the interval between the final click and the button press in the motor task. Task-related activity was therefore modeled at button-press onsets to provide a common response-centered model across tasks while capturing the motor timing response. No separate regressor was included for the stimulus period because regularity-related information established earlier in the sequence could be carried forward into subsequent processing, including processing of the perceptual target interval and the response. Accordingly, sequence-related and response-related processing were not independently estimated, and the observed regularity effect cannot be assigned to a specific processing stage, such as beat finding and beat prediction (Grahn and Rowe, 2013), or response preparation. Future studies should use designs that more clearly separate these processing stages.

In conclusion, the present study found no evidence that the effect of temporal regularity on brain activity differed between perceptual and motor timing under closely matched task structures. Across the two tasks, the regular condition was associated with greater activity in the left basal ganglia, broadly consistent with previous evidence for basal ganglia involvement in beat-based timing. Although the nonsignificant interaction does not establish shared neural mechanisms of temporal regularity processing across perceptual and motor timing, the present findings suggest that task structure and the temporal focus of analysis are important considerations when comparing neural activity across perceptual and motor timing paradigms.

## Author contributions: CRediT

Mitsuki Niida: Conceptualization, Methodology, Software, Investigation, Formal analysis, Data curation, Validation, Visualization, Writing – original draft, Writing – review and editing, Funding acquisition, Resources, Project administration. Yuxiang Yang: Investigation, Writing – review and editing. Toyoki Yamagata: Investigation, Writing – review and editing. Kenji Ogawa: Methodology, Software, Validation, Writing – review and editing, Supervision, Funding acquisition, Resources. All authors read and approved the final manuscript.

## Data availability statement

The unthresholded group-level statistical maps are openly available on NeuroVault (https://neurovault.org/collections/VOJUNBLJ/). The trial-level behavioral data and participant-level ROI parameter estimates underlying Figures 3, 6, and 7 are openly available on figshare (https://doi.org/10.6084/m9.figshare.34056672). Other materials are available from the corresponding author upon reasonable request.

## Declaration of generative AI and AI-assisted technologies in the manuscript preparation process

Statement: During the preparation of this work the authors used generative AI tools (ChatGPT and Claude) in order to assist with editing statistical analysis code, improving the manuscript language and organization for readability and clarity, and conducting quality checks on the manuscript. After using these tools, the authors reviewed and edited the content as needed and take full responsibility for the content of the published article.

