## Supplementary Table S1 for "Comparing the effects of temporal regularity on brain activity during perceptual and motor timing"

### Supplementary material

**Table S1: Bayes factors for the task × regularity interaction across ROIs and prior scales**

| ROI | Prior scale ($r$) | | | |
| --- | --- | --- | --- | --- |
| | 0.5 | $\sqrt{2}/2$ | 1 | $\sqrt{2}$ |
| Caudate L | 2.95 | 3.90 | 5.28 | 7.29 |
| Caudate R | 1.77 | 2.23 | 2.93 | 3.97 |
| Putamen L | 2.54 | 3.30 | 4.44 | 6.09 |
| Putamen R | 1.95 | 2.48 | 3.27 | 4.45 |
| Pallidum L | 1.81 | 2.29 | 3.02 | 4.09 |
| Pallidum R | 1.64 | 2.06 | 2.69 | 3.64 |
| Cerebellum IX L | 2.79 | 3.66 | 4.94 | 6.80 |
| Cerebellum IX R | 3.31 | 4.41 | 6.02 | 8.34 |
| Vermis I-II | 1.99 | 2.54 | 3.36 | 4.57 |

Values represent $BF_{01}$ obtained from two-sided JZS Bayesian one-sample $t$-tests. $BF_{01} > 1$ indicates evidence favoring the null hypothesis of no task-related difference in the regularity effect over the alternative hypothesis. The default Cauchy prior scale was $r = \sqrt{2}/2$, with other scales used for prior sensitivity analysis. L, left; R, right.
